# Mitochondrial TCA Cycle Activity Dictates Cysteine Deprivation-Induced Ferroptosis

**DOI:** 10.64898/2026.11.26.769477

**Authors:** Zhixuan Bian, Peter Chhoy, Abigail Xie, Megan Wong, Shivangi Srivastava, Jeslyn Zhang, Kellen L. Olszewski, Lydia W.S. Finley, Xuejun Jiang

## Abstract

Ferroptosis is an iron-dependent form of cell death driven by lipid peroxidation and is closely coupled to cellular metabolism. Previous work established glutaminolysis as an essential process for cysteine deprivation–induced (CDI) ferroptosis in various cellular models. However, whether glutaminolysis is universally required for CDI-ferroptosis remains unclear. Here we identified several cell lines in which glutamine is dispensable for CDI-ferroptosis. In these cells, glucose-derived pyruvate fuels mitochondrial metabolism and drives CDI-ferroptosis when glutamine is absent, whereas this role of glucose can be replaced by supplementing glutamine or various TCA cycle intermediates. Consistently, pharmacological modulation of mitochondrial pyruvate utilization dictates the requirement of glucose for CDI-ferroptosis, and genetic ablation of aconitase 2, which mediates the consumption of glucose and pyruvate in the TCA cycle, converted glutamine-independent CDI-ferroptosis into glutamine-dependent. Therefore, mitochondrial TCA cycle activity, instead of glutamine or glucose alone, is the central metabolic determinant of CDI-ferroptosis.

## Introduction

Ferroptosis is a regulated form of cell death characterized by iron-dependent lipid peroxidation and dysregulation of redox homeostasis^1–3^. Unlike apoptosis or necroptosis which are mediated by executionary molecules such as activated caspases or MLKL, respectively, ferroptosis arises from the failure or overwhelming of intrinsic antioxidant systems that normally suppress the accumulation of lipid reactive oxygen species (ROS). Central to this process is Glutathione Peroxidase 4 (GPX4), which detoxifies lipid peroxides using glutathione as a cofactor^4^. Perturbations that limit cysteine availability, inhibit GPX4 activity, or increase oxidative lipid metabolism can therefore trigger ferroptotic cell death^5^. For instance, inhibition of the cystine-glutamate antiporter, system xCT, depletes intracellular cysteine, impairs glutathione synthesis, thereby triggering ferroptosis^1^.

Mounting evidence suggests that ferroptosis is tightly linked to cellular metabolism^1,6–8^. Cellular metabolism controls the production of both ROS and antioxidant metabolites. Importantly, the substrates of phospholipid peroxidation, polyunsaturated fatty acyl-containing phospholipids (PUFA-PLs), are essential building blocks of cell membranes, and the lipid metabolic processes for the production and turnover of PUFA-PLs are subjected to close regulation^9–12^.

Mitochondrial metabolism, including Tricarboxylic Acid (TCA) cycle and Electron Transport Chain (ETC) activity, has been implicated in the execution of Cysteine Deprivation-Induced Ferroptosis (CDI-ferroptosis). Particularly, glutamine is essential for CDI-ferroptosis in various cellular models^13,14^. Glutamine serves as a versatile nutrient supporting nucleotide synthesis, redox balance, and anaplerosis of the TCA cycle^15,16^. Through glutaminolysis, glutamine is converted into glutamate and subsequently into α-ketoglutarate, replenishing TCA cycle intermediates that fuel oxidative phosphorylation. Previous studies demonstrated that glutamine deprivation or inhibition of glutaminolysis suppresses CDI-ferroptosis in a variety of cell types, an effect that can be reversed by supplementing TCA cycle intermediates^13,14^.

Glucose, another major carbon source, can also feed into the TCA cycle through the conversion of glucose derived pyruvate into acetyl CoA. However, a prominent feature of cancer metabolism is the Warburg effect, characterized by increased conversion of glucose to lactate even in the presence of oxygen^17,18^. Despite abundant glucose availability, many cancer cells rely substantially on glutamine-derived carbon to support TCA cycle metabolism.

Importantly, the relative contributions of glucose and glutamine to the TCA cycle vary considerably across cellular contexts^19–21^. Related to ferroptosis, while glutaminolysis has been shown to be essential for CDI-ferroptosis in various cell types, it remains unclear whether glutamine is strictly required for CDI-ferroptosis or whether alternative nutrient inputs can support ferroptotic cell death in a similar manner. Particularly, why is glutamine exquisitely required for CDI-ferroptosis of multiple cell types when glucose is available?

Here, we investigated the metabolic requirements underlying CDI-Ferroptosis. We identified several cancer cell lines in which glutamine is dispensable for CDI-ferroptosis. In these cells, glucose-derived metabolic flux and TCA cycle activity can sustain CDI-ferroptosis in the absence of glutamine. Importantly, the dependency of CDI-ferroptosis on glucose or glutamine can be manipulated pharmacologically and genetically by controlling the utilization of glucose in mitochondrial TCA cycle. Collectively, these findings reveal a context dependent metabolic requirement for ferroptosis and establish mitochondrial TCA cycle activity, rather than a specific nutrient, as the key metabolic determinant of CDI-ferroptosis. This study further demonstrates the intricate crosstalk between metabolism and ferroptosis.

## Results

### Glutamine is dispensable for CDI-ferroptosis in some cancer cells

To investigate the role of glutamine metabolism in CDI-ferroptosis, we examined ferroptotic cell death across a panel of cancer cell lines under cystine starvation conditions with or without glutamine. Time-course cell death measurements revealed that cystine starvation robustly induced ferroptosis in HT-1080 cells, while treatment with the ferroptosis inhibitor, ferrostatin-1 (Fer), or removal of glutamine from the culture medium suppressed cell death (Figure 1A-1C). As expected, glutamine deprivation did not affect ferroptosis induced by RSL3, a GPX4 inhibitor (Figure S1A-1B) but significantly suppressed ferroptosis induced by IKE, an xCT inhibitor (Figure S1B), supporting a specific requirement for glutamine in ferroptosis induced by cysteine deprivation but not by direct GPX4 inhibition. This observation was consistent across several cell lines (Figure S1C).

**Figure 1.**
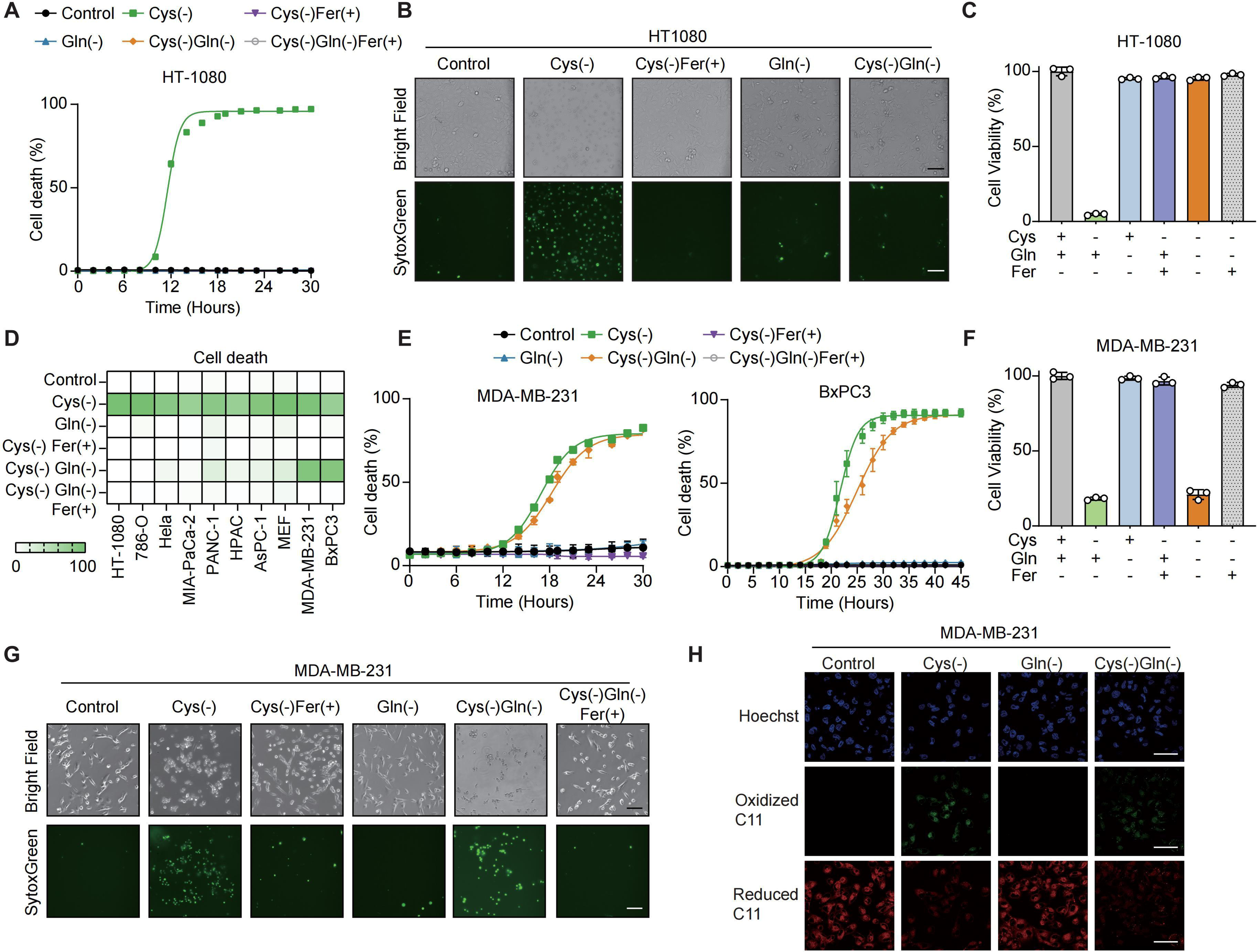
Glutamine is dispensable for CDI-ferroptosis in MDA-MB-231 and BxPC3 cells. (A) Cell death time course measurements in HT-1080 cells cultured in either complete, cystine-free, cystine- and glutamine-free media, treated with or without 10 μM ferrostatin-1 (Fer). (B) Representative brightfield and Sytox Green microscopy images of HT-1080 cells under the same conditions as in (A) for 24 h (scale bar, 100-μm). (C) Cell viability analysis of HT-1080 cells cultured under the same conditions as in (A) for 18 h. (D) Heatmap of cell death as measured by SyTox Green dead cell staining across multiple cell lines (including HT-1080, 786-O, HeLa, MIA-PaCa-2, PANC-1, HPAC, AsPC-1, Mouse Embryonic Fibroblast (MEF), MDA-MB-231 and BxPC3) in response to being cultured in either complete, cystine-free, cystine- and glutamine-free media, treated with or without 10 μM Fer for 30 h. (E) Cell death time course measurements in MDA-MB-231 (left) and BxPC3 (right) cells under the same conditions as in (A). (F) Cell viability analysis of MDA-MB-231 cells under the same conditions as in (A) for 30 h. (G) Representative Brightfield and Sytox Green microscopy images of MDA-MB-231 cells under the same conditions as in (A) for 24 h (scale bar, 100-μm). (H) C11-BODIPY staining showing lipid peroxidation after 6 h of the indicated treatment (scale bar, 50-μm). Data are represented as mean ± SD. See also Figure S1.

To more broadly assess the relationship between glutamine and CDI-ferroptosis, we constructed a cell death heatmap spanning eleven cancer and non-transformed cell lines (Figure 1D). Surprisingly, removal of glutamine did not prevent cystine starvation induced cell death in two tested cancer cell lines, breast cancer MDA MB 231 and pancreatic cancer BxPC3 lines (Figures 1D-1E, 1G and S1E-S1F, S1I). Similarly, glutamine deprivation failed to protect either cell line from IKE- or RSL3-induced cell death (Figure S1D). C11-BODIPY staining revealed that oxidized C11-BODIPY accumulated in both the cystine and cystine/glutamine double starvation groups in MDA-MB-231 and BxPC3 cells (Figure 1H and S1H), whereas in HT-1080 and 786-O cells, the elevated oxidized C11-BODIPY signal observed under cystine starvation was largely eliminated upon glutamine deprivation (Figure S1G). Cell viability assays confirmed that in MDA-MB-231 and BxPC3 cells, glutamine depletion failed to abrogate cystine deprivation-induced death, whereas Fer treatment markedly restored viability (Figure 1F and S1J). These findings suggest that glutamine metabolism is not universally required for CDI-ferroptosis and alternative mechanism(s) may compensate for the loss of glutamine in certain cellular contexts.

### Glucose and TCA cycle intermediates are required for CDI-ferroptosis in glutamine-independent cells

Given that glucose can fuel the TCA cycle, we next examined whether glucose availability contributes to CDI-ferroptosis in MDA-MB-231 and BxPC3 cells under glutamine-deficient conditions. Indeed, glucose deprivation markedly suppressed CDI-ferroptosis in these cells (Figure S2A-S2B). Intriguingly, glucose deprivation has been reported to prevent ferroptosis via AMPK activation and subsequent mitigation of lipogenesis^22,23^, a mechanism presumably independent of mitochondria TCA cycle. To dissect the potential effect of glucose TCA cycle on CDI-ferroptosis from that of the AMPK-mediated regulation, we tested the pharmacological inhibitor of AMPK, Compound C (CC). Consistent with previous reports, CC restored ferroptosis under glucose deprivation conditions (Figure S2A-S2B). To further examine the nutrient requirements governing CDI-ferroptosis, we examined ferroptotic sensitivity under combined nutrient deprivation conditions. Because glutamine was dispensable in CDI-ferroptosis in BxPC3 and MDA-MB-231 cells (Figure 1E), we asked whether glutamine remained dispensable for CDI-ferroptosis in the absence of glucose but presence of CC. In BxPC3 and MDA-MB-231 cells, simultaneous depletion of glutamine and glucose markedly suppressed CDI-ferroptosis even in the presence of CC (Figure 2A, 2C and S2C). This ferroptosis suppression was confirmed by a cell viability assay (Figure 2B). Therefore, in glutamine-independent cells such as BxPC3 and MDA-MB-231 cells, glutamine becomes essential for CDI ferroptosis when glucose is absent, and glucose plays an essential yet AMPK-independent role in CDI-ferroptosis when glutamine is absent. Because both glucose and glutamine can fuel the TCA cycle, we hypothesized that mitochondrial metabolism downstream of these nutrients may drive CDI-ferroptosis. To test this, we supplemented MDA-MB-231 (Figure 2D-2E) and BxPC3 (Figure S2D-S2E) cells with membrane permeable TCA cycle intermediates. Addition of Dimethyl-α-2-oxoglutarate (αKG), succinate, fumarate, or malate restored CDI-ferroptosis in BxPC3 and MDA-MB-231 cells deprived of glutamine and glucose, yet in the presence of CC. Together, these findings support the following hypothesis: both glucose and glutamine sustain CDI ferroptosis by fueling mitochondrial TCA cycle, and the capability of the cell in utilizing glucose for the TCA cycle determines whether glutamine is essential for CDI-ferroptosis in the cell.

**Figure 2.**
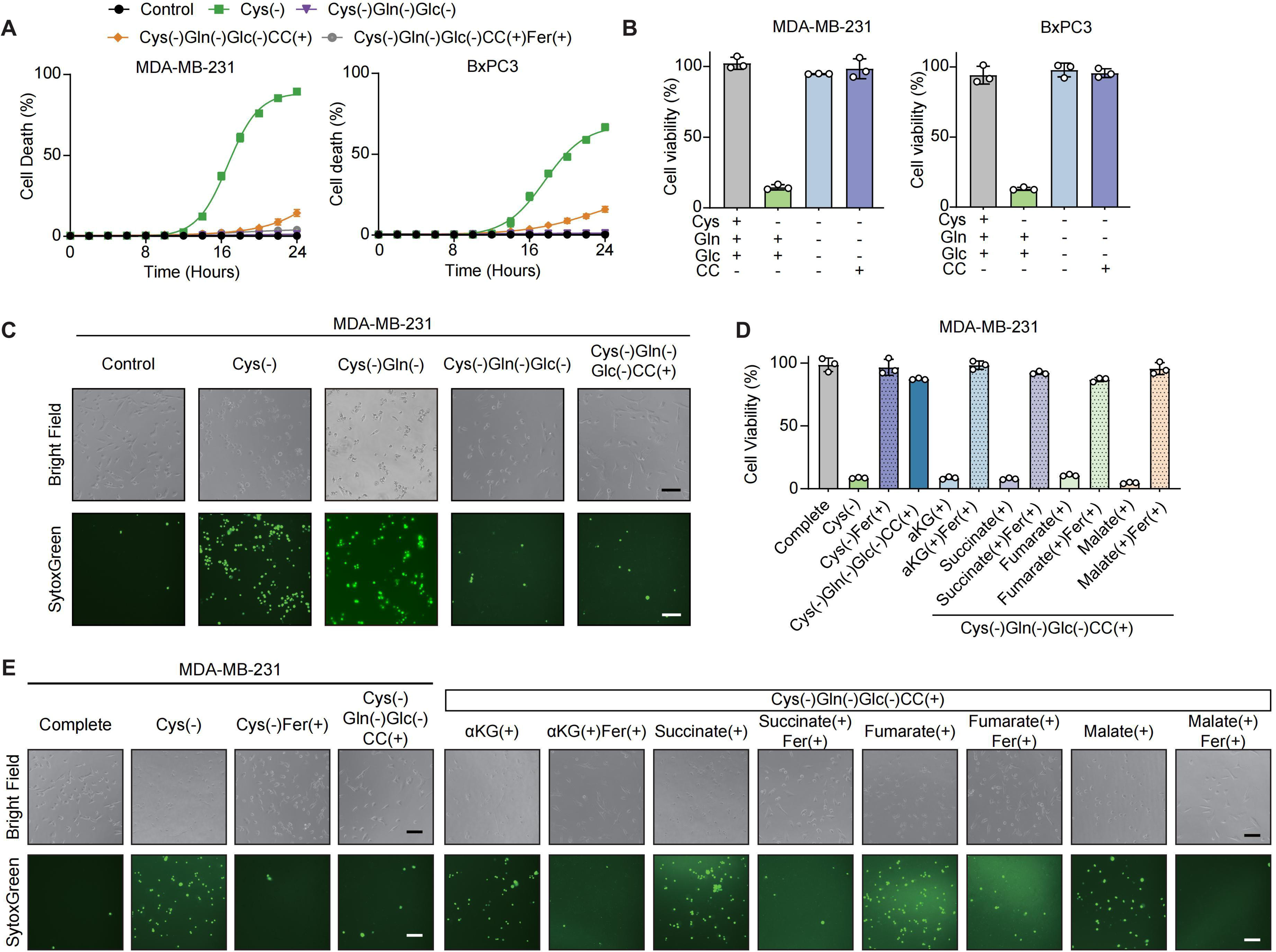
Glucose-derived TCA cycle metabolism promotes CDI-ferroptosis in glutamine-independent cells. (A) Cell death time course measurements in MDA-MB-231 (Left) and BxPC3 (Right) cells cultured in either complete, cystine-free, glucose-free, cystine- and glucose-free media, treated with or without 10 μM Compound C (CC) and with or without 10 μM Fer. (B) Cell viability analysis of MDA-MB-231 (Left) and BxPC3 (Right) cells under the same conditions as in (A) for 24 h and 30h, respectively. (C) Representative brightfield and Sytox Green microscopy images of MDA-MB-231 cells under the same conditions as in (A) for 24 h (scale bar, 100-μm). (D) Cell viability analysis of MDA-MB-231 cells cultured in either complete or cystine-, glutamine-, and glucose-free media treated with or without 10 μM CC, 10 μM Fer, and TCA metabolites 8 mM Dimethyl-α-2-oxoglutarate (α-KG), 8 mM Dimethyl succinate, 5 μM Dimethyl fumarate, or 32 mM Diethyl malate for 24 h. (E) Representative brightfield and Sytox Green microscopy images of MDA-MB-231 under the same conditions as in (D) for 18 h (scale bar, 100-μm). Data are represented as mean ± SD. See also Figure S2.

### Mitochondrial pyruvate metabolism controls CDI-ferroptosis

To directly test this hypothesis, we manipulated the entry of glucose and pyruvate into the TCA cycle and subsequently tested how such manipulation altered the dependency of glutamine in CDI-ferroptosis. Genetically, we generated CRISPR-mediated knockout of Aconitase 2 (ACO2), a key enzyme that mediates the use of glucose and pyruvate in the TCA cycle but is not required for the entry of glutamine into the TCA cycle (Figure 3A). Loss of ACO2 expression in knockout clones of HT-1080, MDA-MB-231 and BxPC3 cells was confirmed by western blot analysis (Figure 3B and Figure S3A, S3C). Time-course cell death measurements revealed that in MDA-MB-231 cells (Figure 3C) and BxPC3 cells (Figure S3D), ACO2 KO ablated CDI-ferroptosis in the absence of glutamine although their wildtype counterparts underwent CDI-ferroptosis independently of glutamine. By contrast, in HT-1080 cells, CDI-ferroptosis was blocked by glutamine deprivation regardless of ACO2 expression (Figure S3B). We also conducted pharmacological analysis to test this hypothesis. Pyruvate generated from glucose enters mitochondria through the Mitochondrial Pyruvate Carrier (MPC) and is converted to acetyl-CoA by the Pyruvate Dehydrogenase (PDH) complex, thereby contributing to TCA cycle flux^24,25^. We treated HT-1080, 786-O, and PANC-1 cells (which all require glutamine for CDI-ferroptosis) with dichloroacetate (DCA), an inhibitor of Pyruvate Dehydrogenase Kinase (PDK) that enhances PDH activity^26^ and promotes pyruvate entry into the TCA cycle (Figure 3D). In the absence of glutamine, DCA treatment restored CDI-ferroptosis (Figures 3E, 3G and S3E-S3F), as well as associated lipid peroxidation as monitored by C11-BODIPY staining (Figures 3H and S3I), in these cells. These results are consistent with the model that enhanced entry of glucose-derived carbon into the TCA cycle converts cells that depend on glutamine for CDI-ferroptosis towards glutamine-independent. Conversely, we asked whether inhibition of mitochondrial pyruvate entry can prevent BxPC3 and MDA-MB-231 cells from undergoing glutamine-independent CDI-ferroptosis. For this purpose, we treated BxPC3 and MDA-MB-231 cells with UK5099, an inhibitor of the MPC^27^ (Figure 3D). Upon glutamine deprivation, UK5099 markedly suppressed CDI-ferroptosis (Figure 3F, 3I and S3G-S3H) and reduced oxidized C11-BODIPY levels (Figure 3J and S3J), indicating that mitochondrial metabolism of glucose-derived pyruvate is required to sustain ferroptosis when glutamine metabolism is absent, i.e., UK5099 treatment converted BxPC3 and MDA-MB-231 cells from undergoing glutamine-independent CDI-ferroptosis to glutamine-dependent.

**Figure 3.**
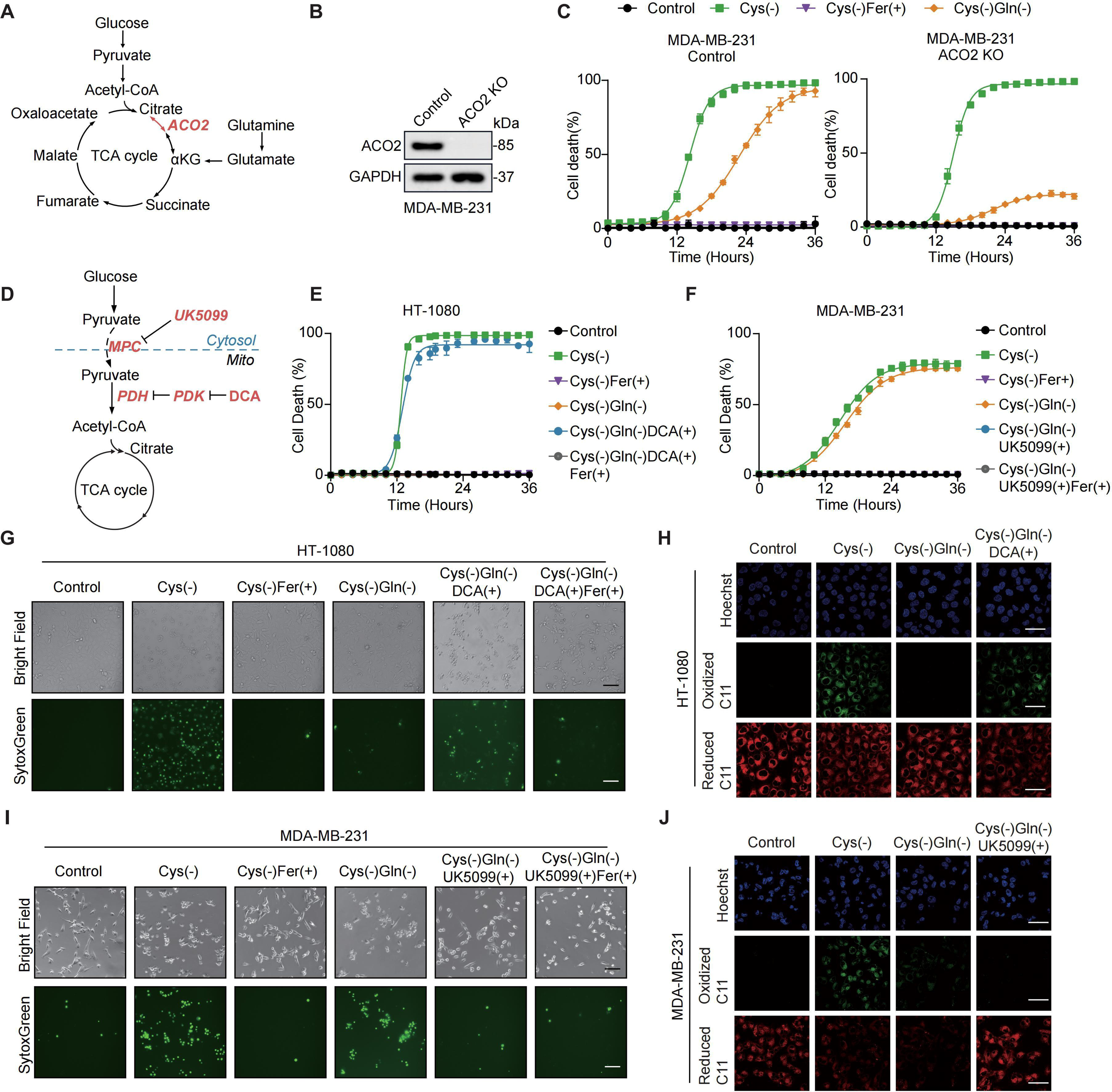
Genetic and pharmacological modulation of mitochondrial pyruvate metabolism regulates CDI-ferroptosis. (A) Schematic model shows the role of Aconitase 2 (ACO2) in the TCA cycle and downstream metabolites. (B) Western blot of ACO2 protein in MDA-MB-231 control and ACO2 KO cells. (C) Cell death time course measurements in MDA-MB-231 WT (left) and MDA-MB-231 ACO2 KO (right) cells cultured in complete, cystine-free, cystine- and Fer-treated, or cystine- and glutamine-free media. (D) Schematic depicting regulation of pyruvate oxidation. (E) Cell death time course measurements in HT-1080 cells cultured in either complete, cystine-free, cystine- and glutamine-free media, treated with or without 10 μM Fer and 5 mM PDK inhibitor dichloroacetate (DCA). (F) Cell death time course measurements in MDA-MB-231 cells, cultured in either complete, cystine-free, cystine- and glutamine-free media, treated with or without 10 μM Fer and 5 μM MPC inhibitor, UK5099. (G, I) Representative brightfield and Sytox Green microscopy images of HT-1080 (G) and MDA-MB-231 (I) cells under the same conditions as in (E) and (F) for 24 h, respectively (scale bar, 100-μm). (H, J) C11-BODIPY staining showing lipid peroxidation after 6 h of the indicated treatment (scale bar, 50-μm). Data are represented as mean ± SD. See also Figure S3.

## Discussion

In this study, we investigated the metabolic requirements underlying cysteine deprivation induced ferroptosis. Previous work established a critical role of glutamine in driving CDI-ferroptosis by replenishing the TCA cycle and supporting mitochondrial metabolism^13,14^. However, our current findings revise this metabolic framework, demonstrating that glutamine is not universally required for CDI-ferroptosis. Instead, we identify a subset of cancer cell lines in which glucose-derived metabolic flux into the mitochondrial TCA cycle is used in place of glutamine to sustain CDI-ferroptotic cell death.

A central thesis emerging from this work is that mitochondrial TCA cycle activity, rather than glutamine alone, acts as a key metabolic determinant controlling ferroptotic susceptibility. In cells that rely heavily on glutaminolysis, glutamine metabolism provides the primary anaplerotic input necessary to sustain TCA cycle intermediates^18,28,29^ and promote ferroptosis^13,14^. In contrast, in specific cellular models examined, glucose derived pyruvate can maintain TCA cycle activity even in the absence of glutamine^30–32^. Consistent with this model, in the absence of glutamine, removal of glucose markedly suppressed ferroptosis in glutamine-independent cells, whereas supplementation with glutamine or TCA cycle intermediates restored CDI-ferroptosis. In addition, our genetic and pharmacological analysis further demonstrate that artificially blocking or forcing the entry of glucose into the mitochondrial TCA cycle can convert cells from being able to undergo glutamine-independent CDI-ferroptosis into glutamine-dependent, and vice versa.

The precise metabolic output of the TCA cycle that promotes CDI-ferroptosis remains unresolved. Our findings establish an association between utilization of glucose-derived carbon through the TCA cycle and glutamine dependency of CDI-ferroptosis, but downstream metabolites, redox output, or other metabolic consequences responsible for promoting ferroptosis remain unknown. To make the scenario even more complicated, the TCA cycle is a highly interconnected metabolic network and its intermediates can be diverted from mitochondria, in a context-dependent manner, to support diverse biosynthetic and metabolic processes. It remains an open question whether differences in how cells partition carbon between the canonical TCA cycle and biosynthetic pathways contribute to their differential dependence on glutamine during cystine deprivation.

Beyond ferroptosis, this work also has broader impact on cellular metabolism, such as aerobic glycolysis of cancer, i.e., the Warburg effect. While the presence and preference of fuels (glutamine versus glucose) for the mitochondrial TCA cycle determines the susceptibility of the cell to CDI-ferroptosis, mechanistically, how most cultured cancer cells rely heavily on glutamine to sustain the TCA cycle, despite abundant glucose availability, remains poorly understood. Related, as aerobic glycolysis can coexist with mitochondrial glucose oxidation, the mechanisms determining how glucose-derived carbon is partitioned between these two distinct routes are not well defined. Presumably, activities such as MPC, PDH, and PDK determine the utilization of glucose and pyruvate in the TCA cycle, and enzymes responsible of glutaminolysis control the use of glutamine. As such, expression level and mutational status of their corresponding genes may determine the use of glucose versus glutamine in the TCA cycle. Perhaps a more important question is: how do specific biological conditions rewire the fuel preference of the TCA cycle, be it through transcriptional regulation or certain posttranslational enzymatic regulation, and what is the biological effect or “purpose” of such rewiring?

In summary, this work reveals that the metabolic requirements for CDI-ferroptosis are context-dependent and shaped by the availability of nutrients, as well as the capability of the cells in using certain nutrients but not others, to feed the TCA cycle. While glutaminolysis has previously been considered essential for CDI-ferroptosis, our results demonstrate that glucose metabolism can substitute for glutamine under certain cellular contexts. Again, a fundamentally important question beyond ferroptosis is, what is the molecular underpinning that determines whether the cell prefers certain nutrients over others in a specific metabolic process, in this case, glucose versus glutamine in mitochondrial metabolism?

## Acknowledgement

This research was supported by NIH P01CA291697, NIH R01CA204232, NIH R01CA258622, and a grant from the Mr. William H. and Mrs. Alice Goodwin and the Commonwealth Foundation for Cancer Research and The Center for Experimental Therapeutics of the Memorial Sloan Kettering Cancer Center (MSKCC) (to X.J.). It was also supported by NCI cancer center core grant P30 CA008748 to MSKCC.

This work was supported by NIH Grants R01CA204232 (X.J.) and R01CA258622 (X.J.).

## Materials and Methods

### Antibodies

For Western blotting, primary antibodies against ACO2 (D6D9, #6922), GAPDH (14C10, #2118), were purchased from Cell Signaling Technologies.

### Cell culture

HT1080, MIA-PaCa-2, PANC-1, HeLa, MEF, and MDA-MB-231 cells were cultured in high-glucose Dulbecco’s Modified Eagle’s Medium (DMEM) 786-O, AsPC-1, and BxPC3 cells were cultured in Roswell Park Memorial Institute (RPMI) medium.

HPAC cells were cultured in Dulbecco’s Modified Eagle Medium/Nutrient Mixture F-12 (DMEM/F-12) medium. All the media were supplemented with 10% FBS, 2 mM L-glutamine, and 100 U/mL Penicillin/Streptomycin.

All cell lines were maintained at 37◦C in a humidified incubator with 5% CO_2_.

Cystine-free, glucose-free, glutamine-free, cystine- and glucose-free, cystine- and glutamine-free, cystine-, glucose-free, and glutamine-free DMEM, RPMI or DMEM/F-12 were supplemented with 10% dialyzed Fetal Bovine Serum (diFBS) and 100 U/mL penicillin-streptomycin.

For experiments with nutrient-depletion treatments, cells were first seeded in replete medium with all supplementations as stated above and allowed to adhere overnight. The following day, cells were gently washed with pre-warmed Phosphate-Buffered Saline (PBS) and switched to deficient medium to initiate starvation conditions.

All media was produced via MSKCC Media Preparation Core Facility.

BxPC3 were a kind gift from the Maria Akhmanova Lab (Memorial Sloan Kettering Cell Biology Program).

### Cell death assay

Cells were seeded in 24-well plates at a density of 40,000-80,000 cells per well and cultured under replete medium conditions day before experiments. Cells were then stained with Hoechst 33342, trihydrochloride trihydrate nucleic acid stain (0.1 μg/mL) for 30 min, followed by a gentle wash with 1x PBS, after which, cells were treated with the indicated experimental conditions.

Dead cells were labeled using 5 nM Sytox Green Nucleic Acid Stain. Cells were incubated in a BioTEk BioSpa 8 system linked to a Cytation 5 imager and were captured using an automated protocol every 2 h. Images were taken per well using a BioTek 4x objective and stitched together using Gen 5 software, where live (Hoechst) and dead cells were counted. Cell death was calculated by dividing the number of Sytox Green-positive cells by the total number of Hoechst 33342-positive cells. Representative images were acquired at the indicated time points using an inverted microscope (Nikon, ECLIPSE Ti2) in the bright-field and 488-nm fluorescence channels.

### Cell viability assay

Cells were seeded in a 96-well plate at a density of 10,000-15,000 cells per well and cultured under replete medium conditions overnight. Following this, cells were treated according to each specified condition for 18 h-30h. CellTiter-Glo Luminescent Cell Viability Assay was used to measure cell viability (ATP levels). Relative ATP levels were determined by normalizing to untreated controls samples.

### C11-BODIPY staining

40,000–60,000 cells were seeded into glass-bottom 24-well plates and cultured overnight to allow cell attachment. The following day, C11-BODIPY was diluted in HBSS to a final concentration of 2 μM and incubated with cells at 37°C for 30 min. Cells were then washed once with PBS and subjected to the indicated treatments. At 6–8 h after treatment, fluorescence images were acquired using a Leica SP8 confocal microscope. The reduced (non-oxidized) form of C11-BODIPY was detected using excitation at 561 nm with emission collected at approximately 590-620 nm, whereas the oxidized form was detected using excitation at 488 nm with emission collected at approximately 510-550 nm.

### Generation of Aconitase 2 (ACO2) CRISPR knockout cells

Guide RNA sequence CACCGAGCGAGGCAAGTCGTACCTG targeting ACO2 was used. The LentiCRISPR v2 (Addgene #52961) expression plasmid encoding the ACO2 guide RNA was used to generate lentivirus to infect into HT-1080, MDA-MB-231 and BxPC3 cells. Following infection, cells were subjected to puromycin selection (2μg/mL) to enrich for successfully transduced ACO2 knockout cells. Both cell lines were then expanded for downstream analyses. Western blot was performed to determine ACO2 knockout clones.

### Statistical Analysis

Statistical analysis between two groups were done using an unpaired Student’s t test. Multiple group comparisons were accomplished using one-way analysis of variance (ANOVA). Statistical tests were carried out using GraphPad Prism version 11.0 and a p-value of less than 0.05 was considered significant. The bars in graphs represent means ± SD.

### Western Blot

Cells were lysed in RIPA buffer and lysates were boiled. Samples were then separated by SDS-PAGE prior to transfer onto nitrocellulose membranes. These were placed in 5% skim milk for 1 h at room temperature for blocking and incubated with primary antibodies overnight at 4 °C. Following 3x TBST washes, membranes were incubated for 1 h at room temperature with HRP-conjugated secondary antibodies. Membranes underwent 3x TBST washes before protein bands were visualized using Clarity Western ECL Substrate (Bio-Rad) and imaged with an Amersham Imager 600 (GE Healthcare Life Sciences).

