## Supplemental Figures for "Mitochondrial TCA Cycle Activity Dictates Cysteine Deprivation-Induced Ferroptosis"

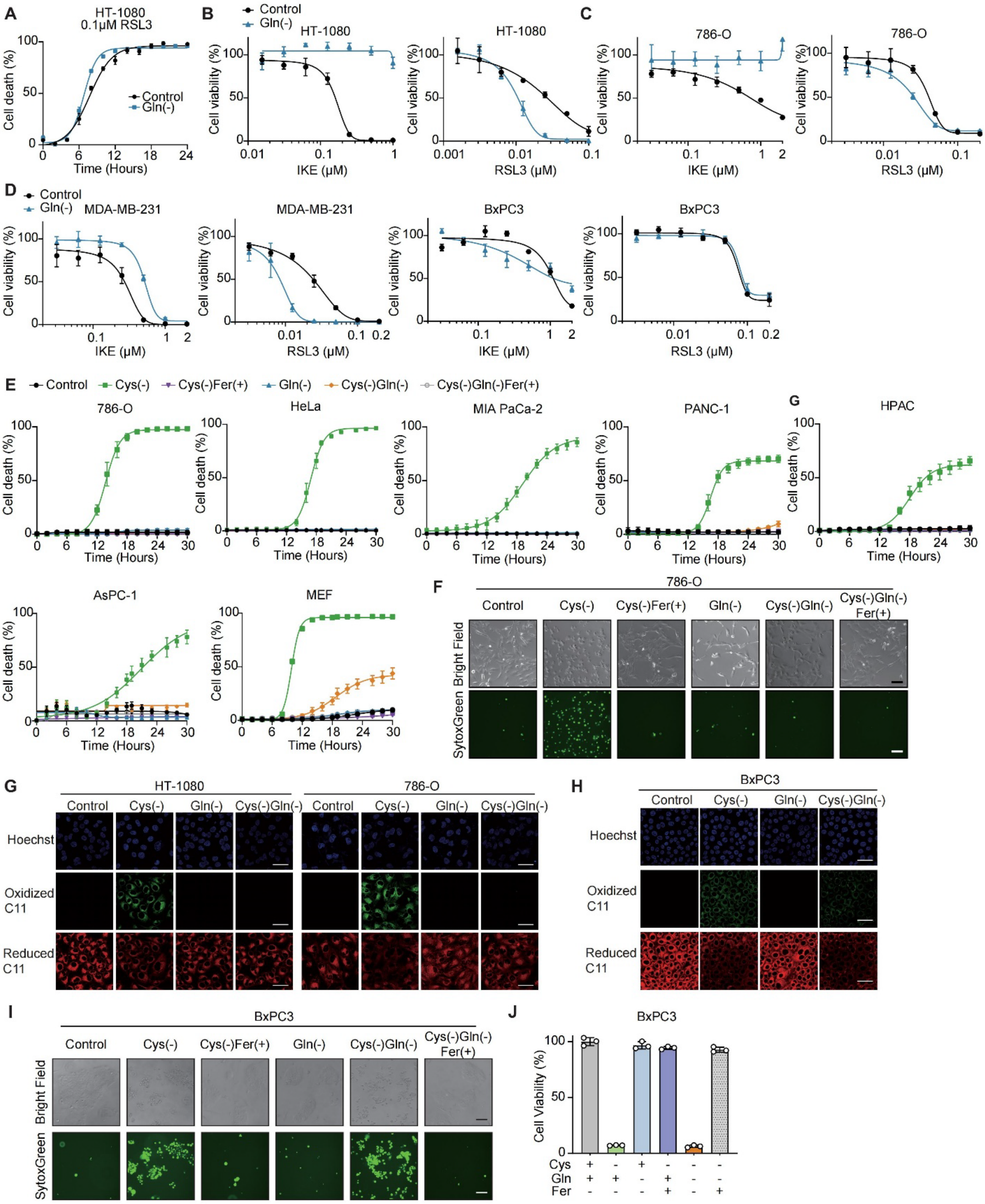


**Figure S1. Glutamine dependency in ferroptosis varies across cell lines and induction conditions** (A) Cell death time course measurements in HT-1080 cells cultured in complete or glutamine-free media, treated with 0.1 µM RSL3. (B-C) Cell viability of HT-1080 (B) and 786-O (C) cells treated with the indicated concentrations of IKE or RSL3 for 18–24 h. (D) Cell viability of MDA-MB-231 and BxPC3 cells treated with the indicated concentrations of IKE or RSL3 for 24 h and 40 h, respectively. (E) Cell death time course measurements in 786-O, Hela, MIA-PaCa-2, PANC-1, HPAC, AsPC-1 and MEF cells cultured in either complete, cystine-free, cystine- and glutamine-free media, treated with or without 10 μM ferrostatin-1 (Fer). (F) Representative brightfield and Sytox Green microscopy images of 786-O cells under the same conditions as in (E) for 24 h (scale bar, 100-μm). (G-H) C11-BODIPY staining of HT-1080/786-O (G) and BxPC3 (H) cells after 6 h of the indicated treatment (scale bar, 50-μm). (I) Representative Brightfield and Sytox Green microscopy images of BxPC3 cells cultured under the same conditions as in (E) for 30 h (scale bar, 100-μm). (J) Cell viability analysis of BxPC3 cells cultured under the same conditions as in (E) for 30 h.

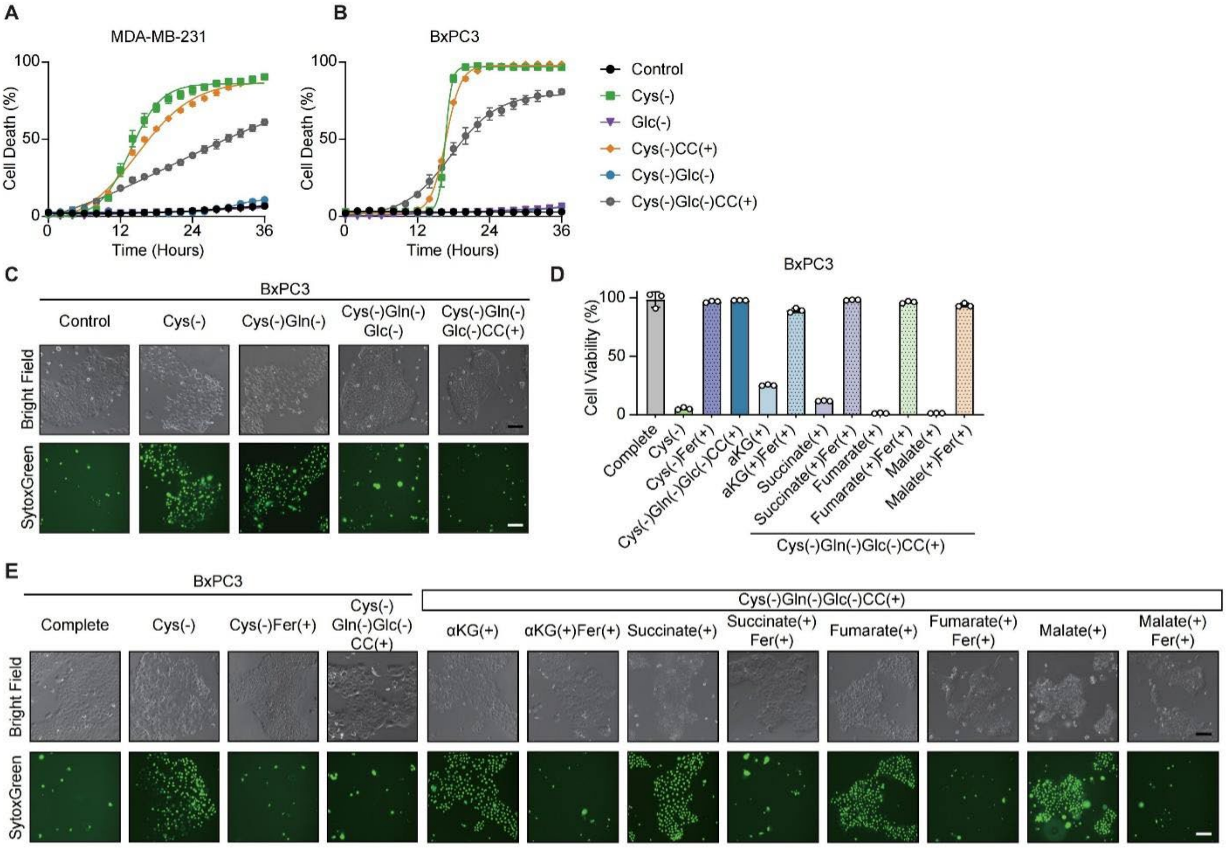


**Figure S2 Glucose-dependent TCA cycle metabolism support CDI-ferroptosis in glutamine-independent cells.**

(A-B) Cell death time course measurements in MDA-MB-231 (A) and BxPC3 (B) cells cultured in either complete, cystine-free, glucose-free, cystine- and glucose-free media, treated with or without 10 μM Compound C (CC). (C) Representative brightfield and Sytox Green microscopy images of BxPC3 cells under the same conditions as in (A) for 30 h (scale bar, 100-μm). (D) Cell viability analysis of BxPC3 cells cultured in either complete or cystine-, glutamine-, and glucose-free media treated with or without 10 μM CC, 10 μM Fer, and TCA metabolites 8 mM Dimethyl-α-2-oxoglutarate (αKG), 8 mM Dimethyl succinate, 5 μM Dimethyl fumarate, or 32 mM Diethyl malate for 30 h. (E) Representative brightfield and Sytox Green microscopy images of BxPC3 cells under the same conditions as in (D) for 30 h (scale bar, 100-μm).

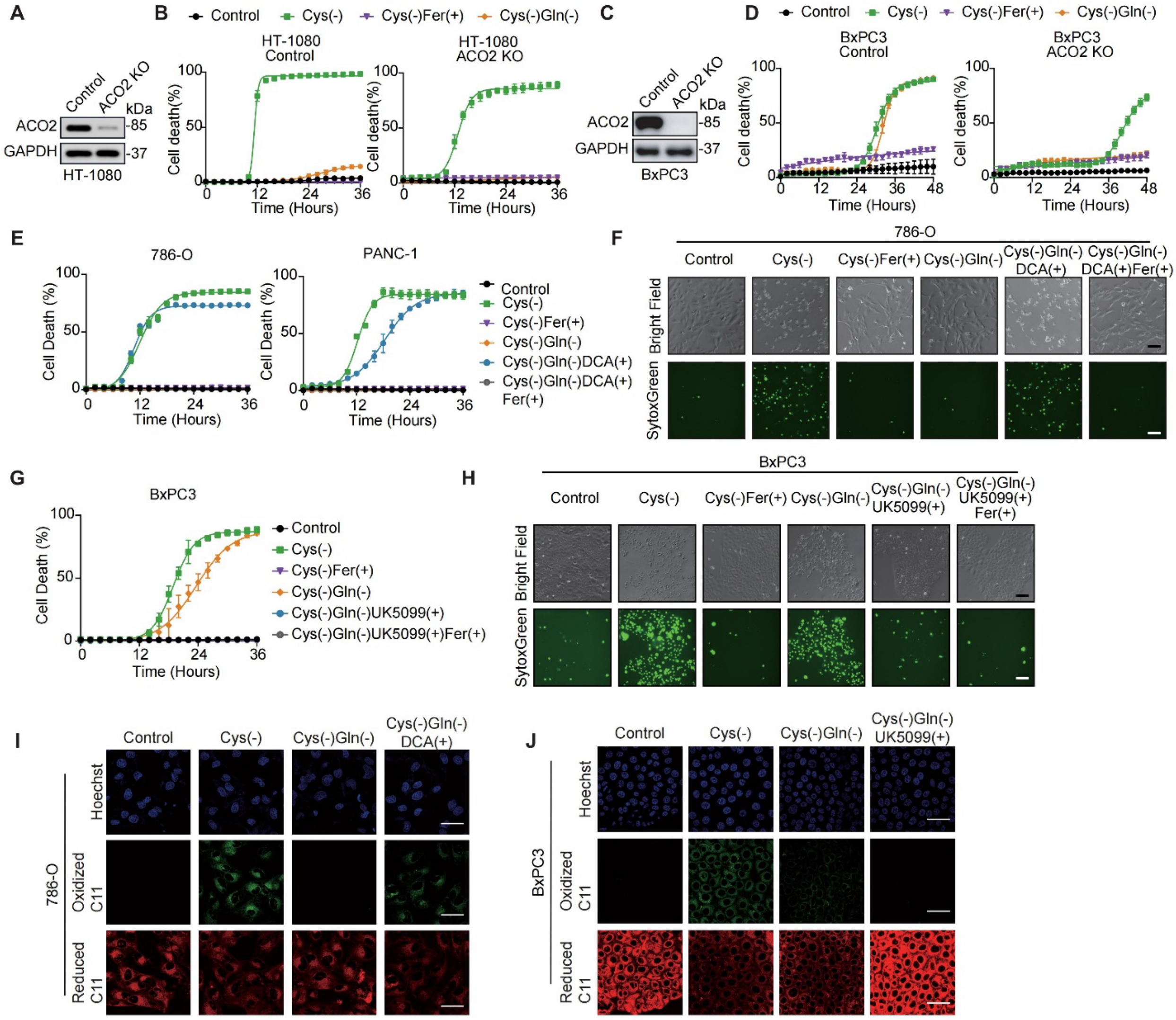



**Figure S3. Genetic and pharmacological manipulation of mitochondrial pyruvate metabolism switches the nutrient requirements for CDI-ferroptosis.**

(A, C) Western blot of ACO2 protein in HT-1080 ACO2 KO (A) and BxPC3 ACO2 KO (C) cells. (B) Cell death time course measurements in HT-1080 WT (Left), HT-1080 ACO2 KO (Right) cells cultured in either complete, cystine-free, cystine- and glutamine-free media, treated with or without 10 μM Fer. (D) Cell death time course measurements in BxPC3 WT (Left), BxPC3 ACO2 KO (Right) cells cultured under the same conditions as in (B). (E) Cell death time course measurements in 786-O (left) and PANC-1 (right) cells, cultured in either complete, cystine-free, cystine- and glutamine-free media, treated with or without 10 μM Fer and 5 mM PDK inhibitor dichloroacetate (DCA). (F) Representative brightfield and Sytox Green microscopy images of 786-O cells cultured under the same conditions as in (E) (scale bar, 100-μm). (G) Cell death time course measurements in BxPC3 cells, cultured in either complete, cystine-free, cystine- and glutamine-free media, treated with or without 10 μM Fer and 5 μM mitochondrial pyruvate carrier inhibitor UK5099. (H) Representative brightfield and Sytox Green microscopy images of BxPC3 cells cultured under indicated conditions (scale bar, 100-μm). (I-J) C11-BODIPY staining of 786-O (I) and BxPC3 (J) cells after 6 h of the indicated treatment (scale bar, 50-μm).
